# LeukoFlux: Zero-Shot Perturbation Modeling for Drug Sensitivity and CAR-T Priming in AML

**DOI:** 10.64898/2026.12.09.772087

**Authors:** Yusuf Bayindir

## Abstract

Acute myeloid leukemia (AML) exhibits extensive genetic heterogeneity and frequent relapse driven by variable cell-surface antigen density, limiting the durability of chimeric antigen receptor T-cell (CAR-T) and antibody-drug conjugate (ADC) therapies. Although single-cell perturbation foundation models capture gene-regulatory responses in immortalized cell lines, their zero-shot transferability to primary patient transcriptomes and rational immunotherapy priming remains largely unestablished. We present **LeukoFlux**, a zero-shot computational framework built on the autoregressive transcriptional foundation model `CellGemma-E4B` and a log(1 + CP10K)-calibrated continuous expression decoder. We first benchmarked transcriptional residual prediction across a two-tier single-cell Perturb-seq hierarchy (in-lineage K562 and out-of-lineage pluripotent H1 human embryonic stem cells), where zero-shot reconstruction was modest and did not exceed a simple ridge baseline. Projecting this framework zero-shot onto primary patient RNA-seq profiles from the BeatAML 2.0 cohort (*n* = 707), predicted patient-specific signature reversal stratified ex vivo drug sensitivity (AUC) across clinically active agents, including venetoclax (*r* = −0.49, *p* = 0.030, sharpening to *r* = −0.72 in *NPM1*-mutant blasts, *n* = 7) and sorafenib (*r* = −0.37; pooled standardized *r* = −0.42, *p* = 0.0042), while maintaining null calibration on the inactive AML control palbociclib (*r* = 0.03, *p* = 0.90). Finally, we screened 233 curated oncology- and epigenetics-annotated compounds across five quantile-calibrated myeloid contexts (K562, bulk BeatAML reference, *TP53*-mutant, *FLT3*-ITD, and *NPM1*-mutant; 1,165 simulations) to identify selective inducers of *CD33, IL3RA* (CD123), *CLEC12A*, and *FLT3* penalized against housekeeping perturbation and acute cytotoxicity. LeukoFlux prioritized low-toxicity immune-priming BTK inhibitors (tirabrutinib, ibrutinib), the pan-HDAC inhibitor belinostat, and genotype-selective antigen inducers including rucaparib (*IL3RA* log_2_ FC = +0.0216) and trifarotene, with preranked gene set enrichment confirming robust activation of chemokine signaling pathways across sensitivity cutoffs (FDR < 0.05).

## 1 INTRODUCTION

Acute myeloid leukemia (AML) is characterized by marked clonal heterogeneity across driver genotypes—including *TP53* mutations, *FLT3* internal tandem duplications (*FLT3*-ITD), and *NPM1* mutations—and high relapse rates following conventional chemotherapy or targeted inhibition [1]. While chimeric antigen receptor T-cell (CAR-T) therapies and antibody-drug conjugates (ADCs) targeting myeloid surface antigens (*CD33, IL3RA*/CD123, *CLEC12A*/CLL-1, and *FLT3*) offer potent cytotoxicity, therapeutic durability is frequently compromised by low or heterogeneous baseline antigen density on leukemic blasts [3]. Pharmacological “antigen priming” with small molecules can elevate surface target density prior to cellular immunotherapy, yet experimentally screening hundreds of clinical compounds across genetically distinct primary AML subtypes is resource-prohibitive.

Recent single-cell perturbation foundation models learn genome-wide transcriptional response grammars from large-scale Perturb-seq screens [5, 6]. However, two barriers limit their translational deployment in precision oncology: (i) distributional mismatch between single-cell log(1+CP10K) profiles and bulk primary patient RNA-seq cohorts, and (ii) the lack of multi-objective screening criteria that separate selective surface-antigen induction from non-specific genotoxic stress. To address these gaps, we introduce **LeukoFlux**, a zero-shot computational framework built on the autoregressive transcriptional residual model `CellGemma-E4B` and a continuous expression decoder. Our contributions are threefold:

1. **Two-Tier Single-Cell Benchmark:** We benchmark transcriptional residual reconstruction across both in-lineage Perturb-seq `(K562)` and out-of-lineage pluripotent stem cells `(H1-hESC)`, quantifying cross-lineage regulatory transfer without task-specific fine-tuning.
2. **Zero-Shot Primary Patient Validation:** We project `CellGemma-E4B` zero-shot onto primary BeatAML 2.0 patient transcriptomes (*n* = 707; sensitivity evaluated on a 25-patient subset) and demonstrate significant alignment between predicted signature reversal and ex vivo drug sensitivity (AUC) for venetoclax and sorafenib, including sharpened stratification in *NPM1*-mutant AML.
3. **Multi-Context CAR-T/ADC Priming Screen:** We screen 233 curated compounds across five leukemia contexts (1,165 simulations) under a variance-standardized, cytotoxicity-penalized objective, identifying low-toxicity immune primers and genotype-selective antigen inducers validated by multi-cutoff preranked gene set enrichment analysis (GSEA).

## 2 RELATED WORK

### Transcriptional Perturbation Modeling

Graph-based and deep generative models such as GEARS [6], CPA [4], and scGPT [2] predict cellular responses to genetic or chemical perturbations within observed cell lines. More recently, autoregressive foundation models such as `CellGemma-E4B` formulate perturbation prediction as two-stage residual generation, predicting ordered differential gene tokens `(+GENE/-GENE)` conditioned on baseline expression and chemical SMILES representations before decoding continuous deltas. LeukoFlux builds directly on this residual formulation to test zero-shot transfer into primary patient cohorts.

### Computational Drug Repurposing and Antigen Priming in AML

Signature-reversal methods correlate drug-induced cell-line profiles against disease transcriptional signatures to prioritize candidate therapeutics [7]. In AML immunotherapy, epigenetic agents such as all-trans retinoic acid (ATRA) and histone deacetylase (HDAC) inhibitors have been shown to upregulate myeloid surface antigens such as CD33 and CD38 [3]. LeukoFlux generalizes this paradigm in silico across 233 curated compounds and five AML molecular contexts while explicitly penalizing housekeeping disruption and acute apoptosis.

## 3 METHOD

### 3.1 Two-Stage Autoregressive Residual Decoding

Given a baseline transcriptional state **x**_0_ *∈* ℝ^*G*^ over *G* = 8,048 mapped HGNC protein-coding genes on a log(1 + CP10K) scale and a perturbation specification *u* (CRISPRi target gene or compound SMILES at standardized dose), `CellGemma-E4B` autoregressively generates a sequence of upregulated `(+GENE)` and downregulated `(-GENE)` residual tokens conditioned on **x**_0_ and the global mean shift. The `tahoe ExpressionDecoder`, a calibrated multi-layer perceptron, maps discrete token identities, rank positions, total directional counts, task embeddings, and baseline expression **x**_0_ to continuous log-fold changes:

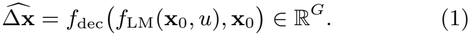

### 3.2 Bulk-to-Single-Cell Quantile Scale Alignment

Primary patient bulk RNA-seq profiles in BeatAML 2.0 [1] exhibit distinct dynamic ranges relative to single-cell log(1 + CP10K) profiles. To harmonize scales without supervised retraining, let 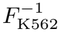 denote the empirical quantile function of unperturbed `K562` single-cell controls (1,000 sampled cells across 8,048 genes). For a bulk subtype centroid **x**_bulk_, we apply monotonic quantile matching:

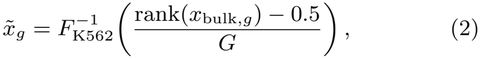

which preserves exact within-sample gene rank order while aligning marginal expression magnitudes to the `ExpressionDecoder` calibration manifold. This alignment is applied to the four BeatAML subtype centroids used in the multi-context CAR-T/ADC screen below (the `K562` context is already on the single-cell scale); the per-patient sensitivity evaluation instead uses BeatAML profiles at their native `norm_exp` scale.

### 3.3 Zero-Shot Patient Sensitivity Evaluation

For each BeatAML patient *i*, we define a patient-specific transcriptional signature 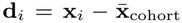 relative to the median expression across the evaluated cohort (healthy bone-marrow controls were not available for this analysis). Given the predicted drug-induced transcriptional change 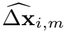 for compound *m*, we compute the reversal score 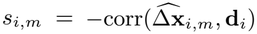 and evaluate Pearson (*r*) and Spearman (*ρ*) correlations of *s*_*i,m*_ against experimental ex vivo drug sensitivity (area under the dose-response curve, AUC_*i,m*_, where lower AUC indicates greater potency). To bound inference cost, sensitivity correlations are evaluated on a fixed random subset of 25 patients (seed 42) spanning 144 patient-drug pairs. To remove baseline potency offsets across drug classes, we standardize *s*_*i,m*_ and AUC_*i,m*_ via within-drug z-scoring prior to pooled evaluation. DNA exome mutation calls `(dbgap_sample_id)` are bridged to RNA-seq profiles `(dbgap_rnaseq_sample)` via BeatAML clinical sample annotations.

### 3.4 Multi-Context CAR-T/ADC Antigen-Priming Objective

We evaluate all *M* = 233 curated oncology- and epigenetics-annotated compounds across *C* = 5 myeloid contexts: (1) `K562` single-cell control (*n* = 1,000 cells), (2) `BeatAML_Primary_Ref` (median across all *n* = 707 BeatAML patients), (3) `BeatAML_TP53_mut` (*n* = 37), (4) `BeatAML_FLT3_ITD` (*n* = 158), and (5) `BeatAML_NPM1_mut` (*n* = 174), yielding 1,165 simulations.

We define three functional gene panels: target surface antigens (*T)*, housekeeping controls (ℋ), and acute cytotoxicity/stress markers (*S*):

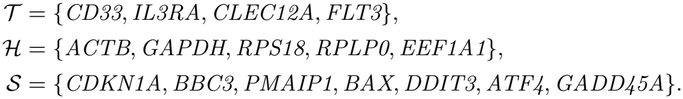

The composite priming score in context *c* is:

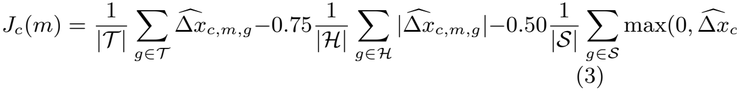

Scores are standardized within each context (*z*_*c*_(*m*) = (*J*_*c*_(*m*)− *µ*_*c*_)/*σ*_*c*_) and averaged across contexts to obtain the global cross-context ranking metric 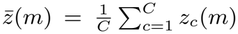. Preranked GSEA against Reactome pathways is performed on predicted transcriptomes of the top-*k* compounds at primary cutoff *k* = 10 (4.3% tail) and sensitivity cutoffs *k ∈* {5, 15} (FDR < 0.05).

## 4 EXPERIMENTS AND RESULTS

### 4.1 Two-Tier Single-Cell Perturb-seq Benchmark

We first evaluated `CellGemma-E4B` across two complementary Perturb-seq benchmarks: (i) in-lineage CRISPRi knockdowns in `K562` cells [5], and (ii) out-of-lineage perturbations in pluripotent `H1` human embryonic stem cells from the Arc Virtual Cell Challenge. On 425 held-out K562 perturbations, CellGemma attained a mean Pearson-*δ* of 0.220, a top-50 differential-expression overlap (DES-50) of 0.131, and a perturbation discrimination score (PDS) of 0.540 (Table 1). Cross-lineage transfer to H1 hESCs was weaker (Pearson-*δ* of 0.110 and 0.125 on the 20 validation and 55 test perturbations, respectively). A simple L2-regularized ridge regression over gene-text embeddings outperformed CellGemma on K562 (Pearson-*δ* 0.307, DES-50 0.184, PDS 0.572), indicating that the foundation model’s zero-shot residual predictions carry limited signal beyond the global mean shift on this benchmark.

**Table 1:** Two-tier single-cell Perturb-seq benchmark (mean per-perturbation metrics; higher is better). Ridge = L2-regularized ridge regression over TF-IDF+SVD gene-text embeddings; global mean-shift predicts the train-set mean delta.

| **Dataset** | **Model** | **Pearson-***δ* | **DES-50** | **PDS** |
|---|---|---|---|---|
| K562 (*n* = 425) | CellGemma-E4B (zero-shot) | 0.220 | 0.131 | 0.540 |
| K562 (*n* = 425) | Global mean-shift | 0.233 | 0.112 | 0.500 |
| K562 (*n* = 425) | Ridge regression | 0.307 | 0.184 | 0.572 |
| H1 hESC – VCC val (*n* = 20) | CellGemma-E4B (zero-shot) | 0.110 | 0.091 | 0.524 |
| H1 hESC – VCC test (*n* = 55) | CellGemma-E4B (zero-shot) | 0.125 | 0.095 | 0.513 |

### 4.2 Zero-Shot Primary Patient Validation (BeatAML 2.0)

Projecting LeukoFlux zero-shot onto 144 patient-drug pairs from a fixed random subset of 25 BeatAML 2.0 patients (seed 42) revealed statistically significant alignment between predicted transcriptional reversal and ex vivo sensitivity across clinically active AML therapeutics (Table 2 and Figure 1). Venetoclax achieved *r* = −0.4862 (*p* = 0.0297, *n* = 20), which sharpened to *r* = −0.7193 within *NPM1*-mutated blasts (Spearman *ρ* = −0.6071, *n* = 7), a small subset that did not reach conventional significance (*p* = 0.068) despite heightened ex vivo potency (mean AUC = 125.5 vs. 160.1 overall). Sorafenib exhibited consistent negative correlation across linear and rank metrics (*r* = −0.3660, *p* = 0.0719, *ρ* = −0.4015, *n* = 25), and pooling within-drug standardized venetoclax and sorafenib predictions yielded *r* = −0.4191 (*p* = 0.0042, *ρ* = −0.4161, *p* = 0.0045, *n* = 45). Conversely, the clinically inactive CDK4/6 inhibitor palbociclib served as a negative control and showed null correlation (*r* = +0.0331, *p* = 0.8996, mean AUC = 218.9), while pan-HDAC inhibition with panobinostat produced the strongest mean signature reversal (0.0393) and lowest mean AUC (81.2) consistent with broad cytotoxic activity. Clinical genotype stratification further confirmed expected *FLT3*-ITD sensitivity shifts for gilteritinib (mean AUC = 71.6 in *FLT3*-ITD vs. 118.1 overall) and midostaurin (151.2 vs. 190.4).

**Table 2:** Zero-shot BeatAML 2.0 patient drug sensitivity validation on a 25-patient subset (144 pairs; correlation of −reversal_pearson vs. ex vivo AUC; lower AUC denotes higher sensitivity).

| **Drug / Cohort** | *n* | **Mean AUC** | **Pearson** *r* **(***p***)** | **Spearman** *ρ* |
|---|---|---|---|---|
| Venetoclax (All) | 20 | 160.1 | −0.4862 (0.0297) | −0.4316 |
| Venetoclax (*NPM1*-mut) | 7 | 125.5 | −0.7193 (0.0684) | −0.6071 |
| Sorafenib (All) | 25 | 184.4 | −0.3660 (0.0719) | −0.4015 |
| Venetoclax + Sorafenib (z) | 45 | — | −0.4191 (0.0042) | −0.4161 |
| Panobinostat (pan-HDACi) | 17 | 81.2 | +0.3521 (0.1658) | +0.2770 |
| Palbociclib (Neg. Control) | 17 | 218.9 | +0.0331 (0.8996) | +0.0907 |

**Figure 1:**
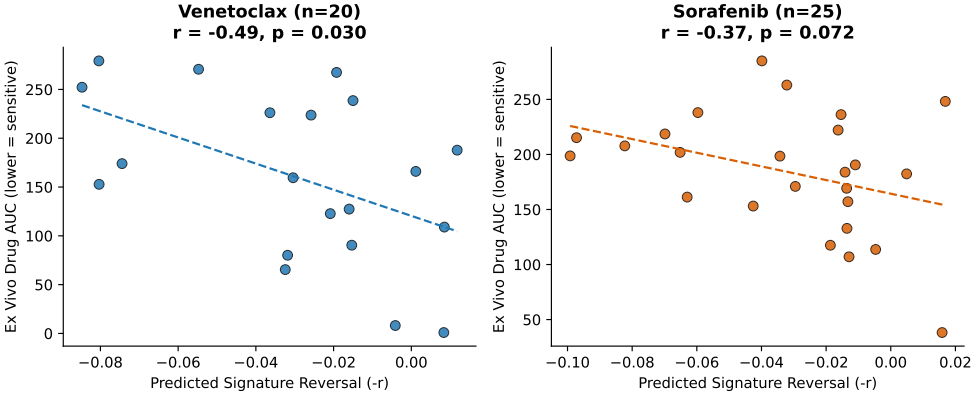
Zero-shot BeatAML 2.0 validation showing inverse correlation between predicted transcriptional signature reversal (−*r*) and ex vivo drug AUC for venetoclax and sorafenib.

### 4.3 Multi-Context CAR-T/ADC Priming Screen

Across 1,165 simulations (233 curated compounds ×5 contexts), LeukoFlux separated low-toxicity immune primers from cytotoxic chemotherapies (Table 3; Figure 2). Bruton tyrosine kinase (BTK) and TEC-family inhibitors dominated the composite ranking, led by tirabrutinib (rank 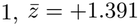), tirabrutinib hydrochloride (rank 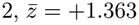), ibrutinib (rank 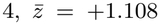), and ritlecitinib (rank 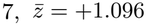), by preserving surface antigen levels while minimizing housekeeping and stress penalties. The pan-HDAC inhibitor belinostat ranked third overall (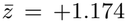) as the top epigenetic modulator, achieving net positive antigen induction (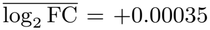) with low cytotoxicity (0.0071).

**Table 3:** Selected top-ranked composite primers and direct antigen inducers from the 233-compound LeukoFlux screen.

| **Rank** | **Compound (Class)** | *z̄* **Score** | **Target** log<sub>2</sub> **FC** | **Cytotox Pen.** |
|---|---|---|---|---|
| 1 | Tirabrutinib (BTKi) | +1.391 | −0.00015 | 0.0167 |
| 3 | Belinostat (HDACi) | +1.174 | +0.00035 | 0.0071 |
| 4 | Ibrutinib (BTKi) | +1.108 | −0.00068 | 0.0111 |
| 11 | Estropipate (ER*α* agonist) | +1.045 | +0.00314 | 0.0071 |
| 19 | Pexidartinib HCl (CSF1R/FLT3i) | +0.941 | +0.00142 | 0.0076 |
| 24 | Rucaparib (PARPi) | +0.938 | +0.00550 | 0.0071 |
| 210 | Daunorubicin Citrate (Topo II) | −1.214 | +0.00307 | 0.0197 |

**Figure 2:**
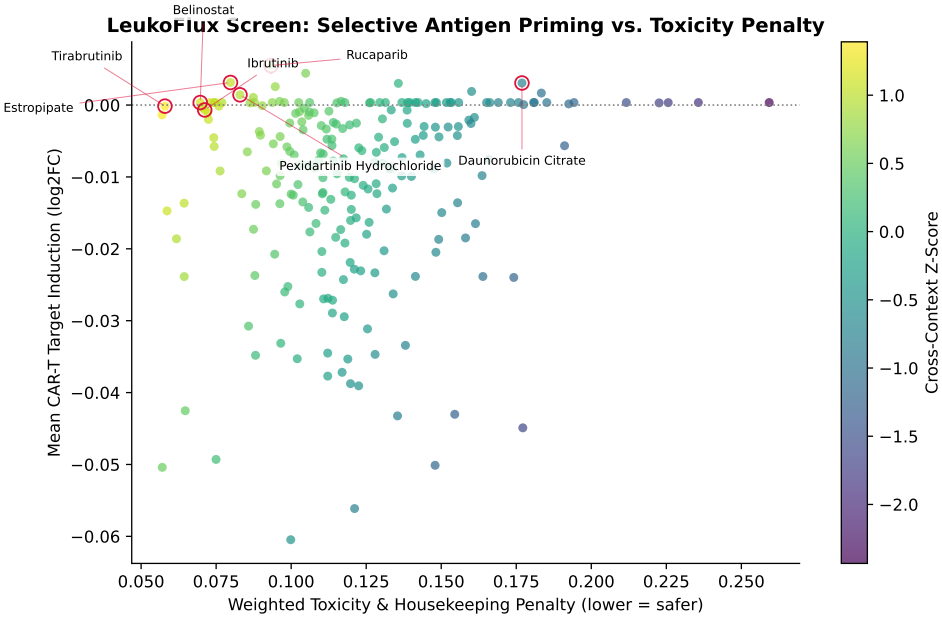
Two-dimensional Pareto analysis of mean CAR-T target induction (log_2_ FC) versus weighted housekeeping and cytotoxicity penalties across all 233 screened compounds.

Inspecting direct target upregulation (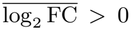) revealed modest, genotype-dependent differences: rucaparib achieved the highest cross-context target induction (+0.00550, driven by *IL3RA* log_2_ FC = +0.0216) and ranked second in *FLT3* -ITD blasts; trifarotene (an RAR*γ*-selective retinoid) ranked first in `BeatAML_Primary_Ref` (+0.0105); pexidartinib ranked first in *NPM1* -mutant AML (*IL3RA* +0.0053); and estropipate selectively induced *CD33* (+0.0114). Conversely, anthracyclines such as daunorubicin citrate (rank 210, cytotoxicity penalty 0.0197) were appropriately penalized despite secondary stress-induced *CD33* elevation (+0.0111). However, the screen’s antigen-induction signal was dominated by the single *FLT3* target, which the model largely repressed; predicted *CD33* and *IL3RA* changes were near-zero and nearly invariant across compounds, and *CLEC12A* was never predicted to change. The apparent genotype-selective inductions therefore reflect sub-0.02 log_2_ FC effects of uncertain biological significance.

Preranked GSEA across sensitivity cutoffs *k ∈* {5, 10, 15} identified 72, 202, and 380 significant Reactome pathways (FDR < 0.05), respectively (Figure 3). Top candidates consistently activated *Chemokine Receptors Bind Chemokines* (`R-HSA-380108`, NES = +1.62 to +1.66) and *Peptide Ligand-Binding Receptors* (`R-HSA-375276`, NES = +1.81), while repressing ectopic *Olfactory Signaling* clusters (R-HSA-381753, NES = −2.23 to −2.29). *Interferon Gamma Signaling* (`R-HSA-877300`) was enriched in individual top hits (NES = +1.61, FDR = 0.011 for tirabrutinib at *k* = 5) but was not consistently significant across the cohort.

**Figure 3:**
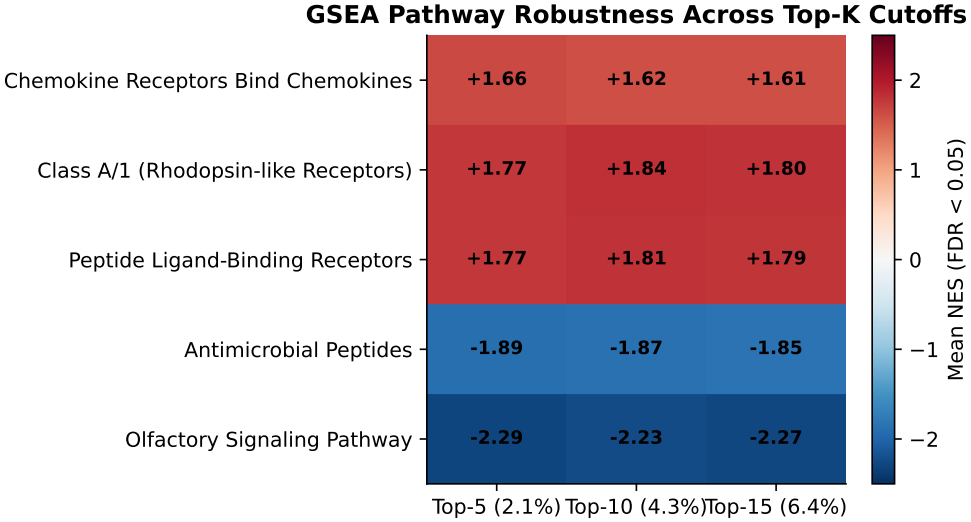
Preranked GSEA normalized enrichment score (NES) concordance across top-*k* sensitivity cutoffs (*k ∈* {5, 10, 15}, FDR < 0.05).

## 5 DISCUSSION AND CONCLUSION

LeukoFlux demonstrates that autoregressive single-cell perturbation foundation models can be applied zero-shot to primary patient AML transcriptomes, and that a multi-objective, safety-regularized screen can prioritize low-toxicity candidates. Beyond partially recapitulating clinical drug sensitivity patterns in BeatAML 2.0, our 233-compound screen suggests combination immunotherapy hypotheses: pairing low-toxicity BTK/HDAC modulators or genotype-selective agents (rucaparib in *FLT3* -ITD, pexidartinib in *NPM1* -mutant AML) with CD33- or CD123-directed CAR-T cells. Several limitations temper these findings: (i) sensitivity correlations were computed on a 25-patient subset, and the *NPM1* -mutant sharpening (*n* = 7) did not reach conventional significance; (ii) patient signatures were defined relative to the cohort median rather than healthy controls, and BeatAML profiles were used at their native scale without quantile alignment; (iii) the two-tier benchmark showed weak zero-shot reconstruction that a ridge baseline exceeded on K562; (iv) predicted antigen induction in the screen was dominated by a single target (*FLT3*) with near-zero *CD33* /*IL3RA*/*CLEC12A* changes; and (v) the analysis relies on mRNA expression as a proxy for cell-surface protein density and static bulk centroids. Future work will re-derive signatures against healthy bone-marrow controls and validate surface-protein induction via multiparameter flow cytometry in primary AML patient-derived xenografts.

## DATA AND CODE AVAILABILITY

Replogle `K562` Perturb-seq data [5], Arc Virtual Cell Challenge (`H1 hESC`) data, and BeatAML 2.0 clinical and RNA-seq data [1] are publicly available through their respective repositories. Source code, quantile-calibration scripts, and complete screening tables will be released publicly upon publication.

## ACKNOWLEDGMENTS

Computational experiments were performed on the Koc University high-performance computing cluster.

